# Cross-Modal Correspondence between Spectral Aperiodicity and Temporal Complexity in Spontaneous Brain Activity

**DOI:** 10.64898/2026.11.30.770357

**Authors:** Jiahui Chen, Jiaqi Gao, Jimin Yan, Hongchi Zhang, Lorenza Colzato, Bernhard Hommel

**Affiliations:** Shandong Provincial Key Laboratory of Brain Science and Mental Health, Faculty of Psychology, Shandong Normal University, No. 88 East Wenhua Road, Jinan, 250014, China

**Keywords:** Aperiodic neural activity, Multiscale entropy, EEG–fMRI coupling, Neural complexity

## Abstract

Aperiodic neural activity is a prominent feature of electrophysiological signals, but its relationship with time-domain measures of spontaneous brain dynamics remains incompletely understood. Here, we examined associations between aperiodic spectral parameters and multiscale entropy (MSE) within and across electroencephalography (EEG) and functional magnetic resonance imaging (fMRI) in 79 healthy young adults. Aperiodic exponent and offset were estimated using two complementary approaches, Fitting Oscillations & One-Over-F (FOOOF) and irregular-resampling auto-spectral analysis (IRASA). MSE was calculated from the corresponding EEG time series and resting-state blood-oxygen-level-dependent (BOLD) signals. Across both EEG processing workflows, EEG-MSE was negatively associated with aperiodic exponent and offset. Furthermore, EEG-MSE was positively associated with whole-brain fMRI-MSE, whereas EEG-derived aperiodic parameters showed negative associations with fMRI-MSE. Voxel- and region-of-interest analyses further identified associations in parietal, precuneus, and frontoparietal regions. By contrast, associations with conventional measures of BOLD signal amplitude and variability were less consistent at the whole-brain level. These findings indicate that spectral aperiodicity and multiscale entropy capture substantially overlapping aspects of spontaneous brain dynamics despite being derived from distinct analytical domains. The convergence of these relationships across EEG and fMRI suggests that both measures are sensitive to a common organizational dimension of intrinsic brain activity while remaining non-identical descriptors of neural signals.

**Significance Statement:** Spectral aperiodicity and multiscale entropy are widely used to characterize spontaneous brain activity, yet they are typically studied within separate analytical traditions. By combining resting-state EEG and fMRI, we show that frequency-domain measures of aperiodic activity and time-domain measures of entropy exhibit robust relationships within EEG and correspond systematically across imaging modalities. These findings suggest that apparently distinct indicators of neural complexity may converge on a shared organizational property of intrinsic brain activity, providing a conceptual bridge between major approaches to studying spontaneous brain dynamics.

## Introduction

Spontaneous brain activity exhibits complex temporal and spectral properties that provide important information about the organization of large-scale neural systems. Although electrophysiological research has traditionally focused on rhythmic oscillations, increasing attention has been directed toward the aperiodic component of neural signals. This component is characterized by a broadband distribution of power that approximately follows a 1/f-like function, with spectral power decreasing as frequency increases (1–3). Its properties are commonly characterized by the aperiodic exponent, which describes the steepness of the power-frequency relationship, and the offset, which reflects broadband power. Aperiodic parameters vary across individuals and cognitive states and have been associated with cognitive processing and behavioral performance (4–6). However, their physiological and functional significance remains under investigation. In particular, aperiodic parameters should not be interpreted as direct or exclusive indicators of a single physiological mechanism. Their estimation depends on spectral characteristics and analytical choices, and different parameterization approaches can yield different estimates (7, 8). Examining aperiodic activity alongside complementary measures of spontaneous brain dynamics may therefore help clarify the properties captured by these parameters. More broadly, aperiodic measures belong to a growing family of approaches aimed at characterizing spontaneous neural dynamics, including entropy-based metrics, signal-variability measures, scale-free activity, and long-range temporal correlations. These approaches are often discussed within separate theoretical frameworks despite being applied to the same spontaneous neural signals. Whether they capture distinct phenomena or partially overlapping manifestations of a more general property of neural organization remains largely unknown.

One such complementary approach is multiscale entropy (MSE), which characterizes the temporal regularity of physiological time series across multiple scales (9, 10). By applying a coarse-graining procedure and calculating sample entropy at successive scales, MSE captures temporal patterns that are not fully described by signal amplitude or variance alone. It has been applied to electrophysiological and hemodynamic signals to characterize spontaneous brain activity and its relationship with cognitive functioning (11–13). However, entropy-based and spectral measures should not be assumed to provide independent descriptions of neural signals. Kosciessa et al. demonstrated that conventional MSE estimates are influenced by spectral properties, challenging a strict distinction between time-domain and frequency-domain measures(14). Thus, investigating the empirical relationship between aperiodic parameters and MSE is important for determining the extent to which these approaches capture shared and distinct properties of spontaneous brain activity. This question is not only methodological but also theoretical. To the extent that entropy-based and spectral measures share substantial variance, conclusions derived from one class of measures may partly generalize to the other, suggesting sensitivity to common features of intrinsic brain dynamics.

A further question is whether relationships between spectral and temporal measures observed in electrophysiological recordings are also reflected in hemodynamic signals. Electroencephalography (EEG) captures electrical activity with high temporal resolution, whereas functional magnetic resonance imaging (fMRI) characterizes spatially distributed changes in blood-oxygen-level-dependent (BOLD) signals. Resting-state BOLD activity exhibits complex temporal organization, including scale-free properties and measurable multiscale entropy (2, 11, 12). Individual differences in BOLD signal variability have also been associated with cognitive-control characteristics (15). Nevertheless, the correspondence between electrophysiological aperiodic parameters, EEG-derived entropy, and fMRI-derived entropy remains insufficiently characterized. In particular, it remains unclear whether individual differences in the spectral organization of spontaneous EEG activity are systematically related to temporal complexity measures derived from both EEG and BOLD signals, and whether such relationships reflect modality-specific phenomena or more general organizational features of spontaneous brain activity.

The present study addressed these questions by combining resting-state EEG and fMRI data from 79 healthy young adults. We estimated the aperiodic exponent and offset using two complementary approaches, Fitting Oscillations & One-Over-F (FOOOF) (3) and irregular-resampling auto-spectral analysis (IRASA) (16), and calculated MSE from the corresponding EEG time series and resting-state BOLD signals. Using two EEG processing workflows allowed us to examine whether the observed associations were consistent across different approaches to spectral estimation and preprocessing.

We formulated three hypotheses. First, we expected EEG-derived aperiodic parameters to be associated with EEG-MSE, reflecting a relationship between spectral and temporal descriptions of spontaneous electrophysiological activity. Second, we expected EEG-MSE to be associated with fMRI-MSE, indicating correspondence between entropy measures derived from electrophysiological and hemodynamic signals. Third, we examined whether EEG-derived aperiodic parameters were associated with fMRI-MSE and whether these relationships showed spatial specificity. Finally, to contextualize these associations, we examined whether EEG-derived measures were also related to conventional measures of BOLD signal amplitude, variability, and local synchrony. Together, these analyses allowed us to evaluate whether frequency-domain and entropy-based measures reflect modality-specific signal characteristics or a broader organizational principle expressed across multiple indicators of spontaneous brain activity.

## Materials and Methods

### Participants

The original dataset comprised 160 university students (23), from which 81 participants were randomly selected for MRI data collection. Two participants were excluded because of missing resting-state fMRI data, resulting in a final sample of 79 healthy young adults (18–21 years; mean age=19.59±1.01 years; 43 females). All participants met MRI eligibility criteria and reported no history of psychiatric or neurological disorders. Mean framewise displacement was below 0.2 mm for all included participants. Written informed consent was obtained from all participants. The study was approved by the Ethics Committee of the School of Psychology at Shandong Normal University and conducted in accordance with the Declaration of Helsinki.

### EEG data processing and parameterization of spectral data

Two complementary approaches were used to estimate the aperiodic component of EEG power spectra. FOOOF separates periodic spectral peaks from the aperiodic background through parameterized spectral fitting (3), whereas IRASA estimates the fractal component by exploiting the different scaling properties of periodic and aperiodic signals under irregular resampling (16). Applying both approaches allowed us to examine whether associations involving aperiodic parameters were consistent across different spectral estimation procedures.

Resting-state EEG data were acquired during six-minute eyes-open recordings using 64 Ag/AgCl electrodes sampled at 500 Hz, with a fixation cross presented to maintain wakefulness. EEG preprocessing was conducted in BrainVision Analyzer. Two separate preprocessing workflows were implemented for subsequent spectral parameterization using FOOOF and IRASA, respectively. The corresponding preprocessed time series were also used for EEG-MSE analyses.

For the FOOOF workflow, data were downsampled to 256 Hz, filtered between 0.1 and 50 Hz, and subjected to artifact rejection using visual inspection and independent component analysis (ICA). Bad channels were interpolated, and the data were average-referenced and segmented into 1-s epochs. Power spectra were parameterized using FOOOF (v1.0.0) in the 3–40 Hz range. The aperiodic exponent and offset were extracted, and values were averaged across the 64 electrodes to obtain global measures. The mean model fit was R^2^>0.94.

For the IRASA workflow, data were filtered between 0.5 and 50 Hz, and artifacts were identified through visual inspection, ICA, and semi-automatic rejection criteria. The cleaned data were segmented into non-overlapping 30-s epochs. IRASA was applied in the 3–40 Hz range, and the aperiodic component was estimated using linear regression in log-log space. Epochs with exponent values outside the 0.5–3.0 range were excluded. Median exponent and offset values were calculated across valid epochs for each channel and subsequently averaged across all 64 electrodes.

Further details of preprocessing and parameter settings are provided in the supplementary information (SI).

### EEG-Multiscale entropy analysis

EEG-MSE was calculated from the preprocessed time-domain signals corresponding to each EEG workflow using the EntropyHub toolkit (24). Multiscale sample entropy was estimated with embedding dimension m=2 and tolerance r=0.15 times the standard deviation of the input time series. Signals were segmented into non-overlapping 30-s epochs, and MSE was calculated across scales 1–5 using the standard coarse-graining procedure (9, 10). Entropy estimates were averaged across valid epochs and electrodes. Finally, entropy values across the five scales were averaged to obtain a global EEG-MSE index for each participant and workflow.

### MRI data acquisition and preprocessing

MRI data were acquired on a 3T Siemens MAGNETOM Prisma scanner equipped with a 64-channel head coil. High-resolution T1-weighted structural images were acquired using a SPACE sequence (TR=2400 ms, TE=3.47 ms, voxel size=0.8 × 0.8 × 0.9 mm^3^). Resting-state functional images were acquired using a simultaneous multi-slice echo-planar imaging sequence (TR=1500 ms, TE=30 ms, voxel size=2.5 × 2.5 × 2.6 mm^3^). Four runs of 184 volumes each were collected. The first four volumes of each run were discarded, and the remaining 720 volumes were concatenated.

Preprocessing was performed using DPARSF (25). The pipeline included slice-timing correction, realignment, co-registration of structural and functional images, tissue segmentation, normalization to MNI space, nuisance regression, temporal filtering, and spatial smoothing. Mean framewise displacement was below 0.2 mm for all participants. Additional acquisition and preprocessing parameters are provided in the SI.

### Calculation of Resting-state BOLD signal variability

Resting-state BOLD signal variability was quantified at three spatial scales: the voxel level, the ROI level, and the whole-brain level. All BOLD signal variability metrics were calculated based on the voxel level first; for ROI level analysis, the mean metric values of each brain region were computed using the Power264 atlas (26); for whole-brain level analysis, global mean values across the whole brain were extracted (for detailed information, see Table 1). To contextualize the relationships involving fMRI-MSE, we additionally examined conventional measures of BOLD signal properties. These included signal standard deviation (SD), mean squared successive difference (MSSD), mean BOLD signal, amplitude of low-frequency fluctuations (ALFF), fractional ALFF (fALFF), regional homogeneity (ReHo), and scale-free properties. Measures were calculated at the voxel level and summarized at the ROI and whole-brain levels where applicable. ROI-level values were extracted using the Power264 atlas. Detailed definitions and computational procedures for these measures are provided in the SI.

**Table 1.** Applicability of fMRI signal variability metrics across different levels of analysis.

| fMRI Metrics | Voxel level | ROI level | Whole-brain level |
|---|---|---|---|
| MSE | √ | √ | √ |
| SD BOLD | √ | √ | √ |
| MSSD BOLD | √ | √ | √ |
| Mean BOLD | √ | √ | √ |
| ALFF | √ | √ | √ |
| fALFF | √ | √ | √ |
| ReHo | √ | √ | √ |
| Scale-free properties | √ | √ | √ |

Note: The check mark (√) indicates that the corresponding metric was calculated at that level of analysis.

### fMRI-Multiscale entropy analysis

The fMRI-MSE computation procedure can be summarized in the following three steps: (1) construct coarse-grained time series based on different scale factors, (2) quantify the sample entropy of each coarse-grained time series, and (3) examine the distribution characteristics of sample entropy across different scale ranges. The length of each coarse-grained time series equals the length of the original time series divided by the scale factor. For scale 1, the time series directly corresponds to the original time series. We used parameters m=1, r=0.35 times the standard deviation of the input time series, and a maximum scale factor of 5 (12, 13) to estimate suitable MSE computation parameters from relatively short BOLD signals. The entropy values across all scale factors were averaged and this average entropy was regarded as the overall MSE of a single voxel-wise BOLD time series.

### Statistical analysis

We examined associations between global EEG-derived measures and fMRI measures at the voxel, ROI, and whole-brain levels. For each EEG workflow, the aperiodic exponent, offset, and EEG-MSE were correlated with the corresponding fMRI measures. Voxel-wise analyses were corrected using Gaussian random field correction (voxel-level p<0.001, cluster-level p<0.05), whereas ROI-level analyses were corrected using false discovery rate (FDR; p<0.05). Whole-brain associations were assessed using Pearson correlations.

Within each EEG workflow, Pearson correlations were also calculated between EEG-MSE and the corresponding aperiodic exponent and offset. Finally, sensitivity analyses examined the consistency of the findings using principal component analysis of the fMRI measures and measures averaged across the four fMRI runs. Further details of the statistical procedures and full details of these sensitivity analyses are provided in the SI (Tables S1–S3).

## Results

### Associations between EEG-MSE and aperiodic parameters

We first examined whether spectral and entropy-based descriptions of spontaneous EEG activity converge despite relying on fundamentally different analytical approaches. In the FOOOF workflow, EEG-MSE was strongly negatively correlated with the aperiodic exponent (r=−0.830, p<0.001) and offset (r=−0.718, p<0.001). Similarly, in the IRASA workflow, EEG-MSE was negatively correlated with the aperiodic exponent (r=−0.819, p<0.001) and offset (r=−0.644, p<0.001). Thus, both workflows revealed substantial associations between frequency-domain and time-domain measures of spontaneous EEG activity (Figure 1).

**Figure 1.**
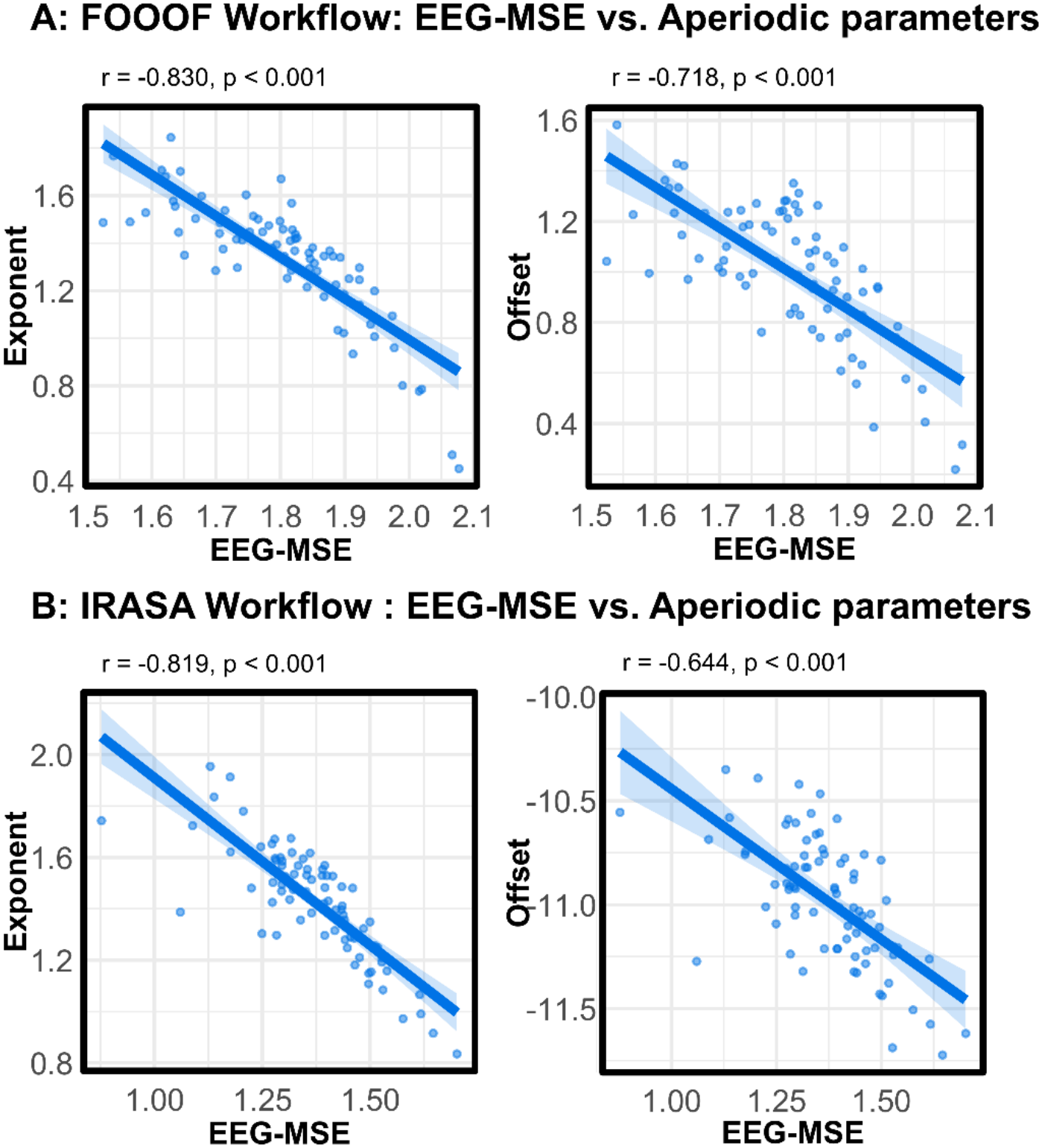
Associations between EEG-MSE and aperiodic parameters derived from the FOOOF and IRASA workflows. Scatter plots illustrate the negative correlations between EEG-MSE and the aperiodic exponent and offset for the FOOOF (A) and IRASA (B) workflows, respectively. Pearson correlation coefficients (r) and p-values are reported for each association.

### Associations between EEG-MSE and fMRI-MSE

At the whole-brain level, EEG-MSE was positively associated with fMRI-MSE in both EEG workflows. This association was significant for the FOOOF workflow (r=0.253, p=0.025) and the IRASA workflow (r=0.241, p=0.033) (Figure 2; Table S4). Voxel-wise analyses further identified positive associations in the inferior parietal lobule and precuneus (Figure 2; Table S5), while ROI-level analyses revealed associations within the frontoparietal control network (Figure 2; Table S6). Thus, individual differences in temporal complexity generalized across electrophysiological and hemodynamic recordings.

**Figure 2.**
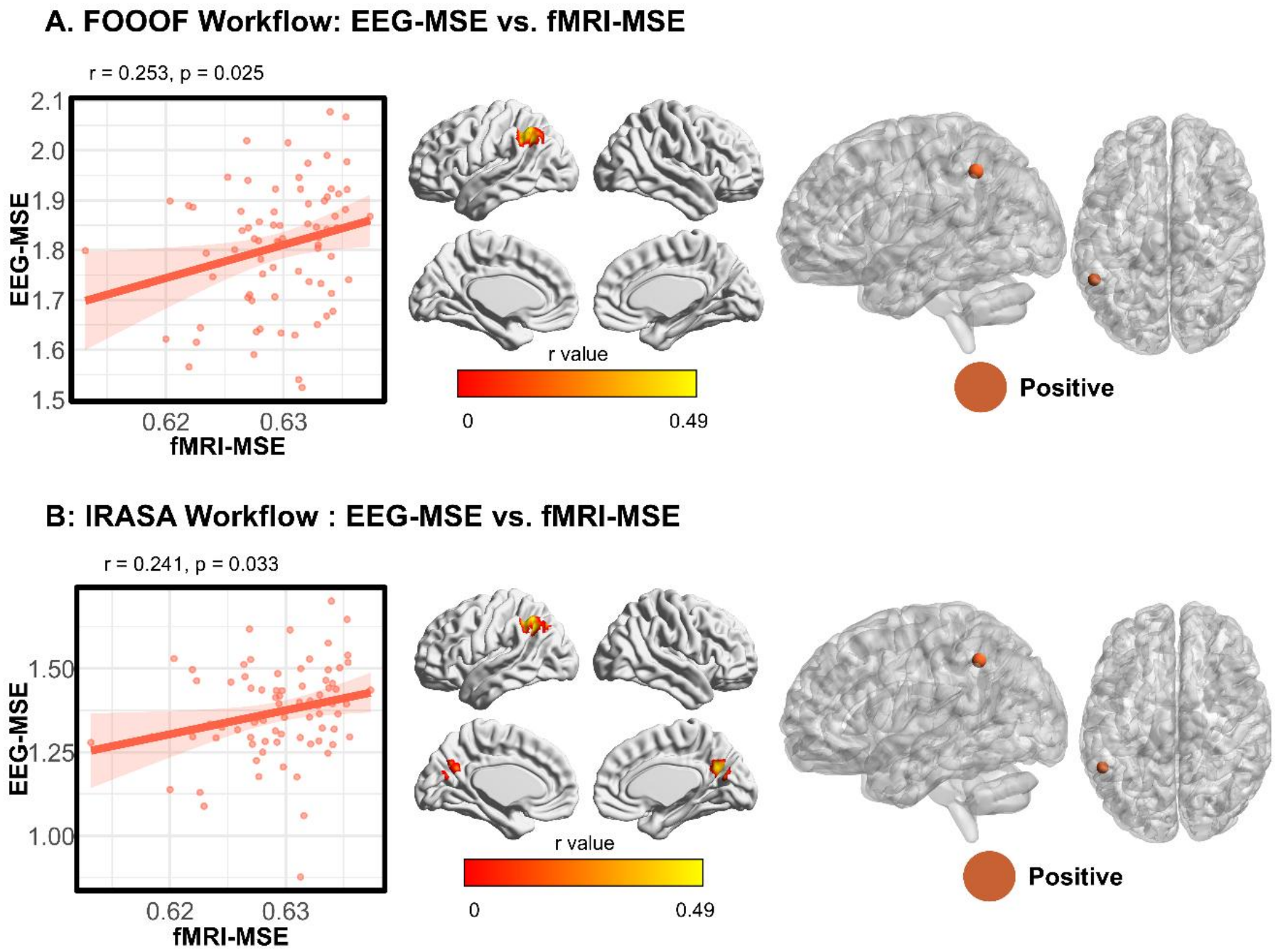
Associations between EEG-MSE and fMRI-MSE derived from the FOOOF and IRASA workflows. Panel A illustrates whole-brain, voxel-level, and ROI-level associations for the FOOOF workflow, and panel B presents corresponding results for the IRASA workflow. Scatter plots show whole-brain correlations. Significant voxel-wise clusters and ROIs within the frontoparietal control network are visualized on the brain surface. Pearson correlation coefficients (r) and p-values are reported for each whole-brain association.

### Associations between aperiodic parameters and fMRI-MSE

Aperiodic EEG parameters were negatively associated with fMRI-MSE at the whole-brain level. In the FOOOF workflow, the exponent (r=−0.268, p=0.017) and offset (r=−0.240, p=0.033) were both negatively correlated with fMRI-MSE (Figure 3; Table S4). The corresponding associations were also significant in the IRASA workflow for the exponent (r=−0.291, p=0.009) and offset (r=−0.274, p=0.015) (Figure 4; Table S4).

**Figure 3.**
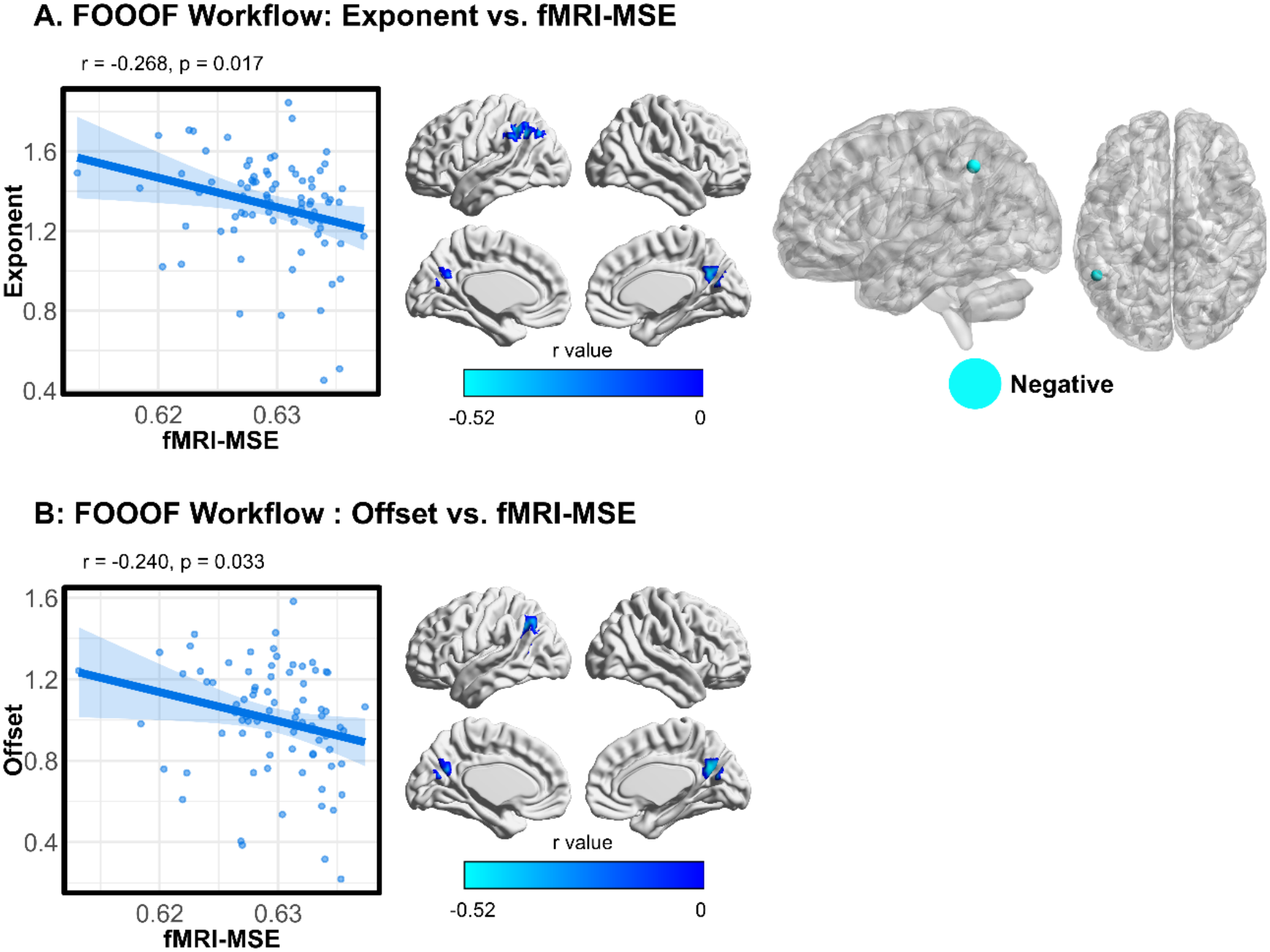
Associations between aperiodic parameters derived from the FOOOF workflow and fMRI-MSE. Panel A illustrates whole-brain, voxel-level, and ROI-level associations for the FOOOF aperiodic exponent, and panel B illustrates whole-brain and voxel-level associations for the FOOOF aperiodic offset. Scatter plots show whole-brain correlations. Significant voxel-wise clusters and ROIs within the frontoparietal control network are visualized on the brain surface. Pearson correlation coefficients (r) and p-values are reported for each whole-brain association.

**Figure 4.**
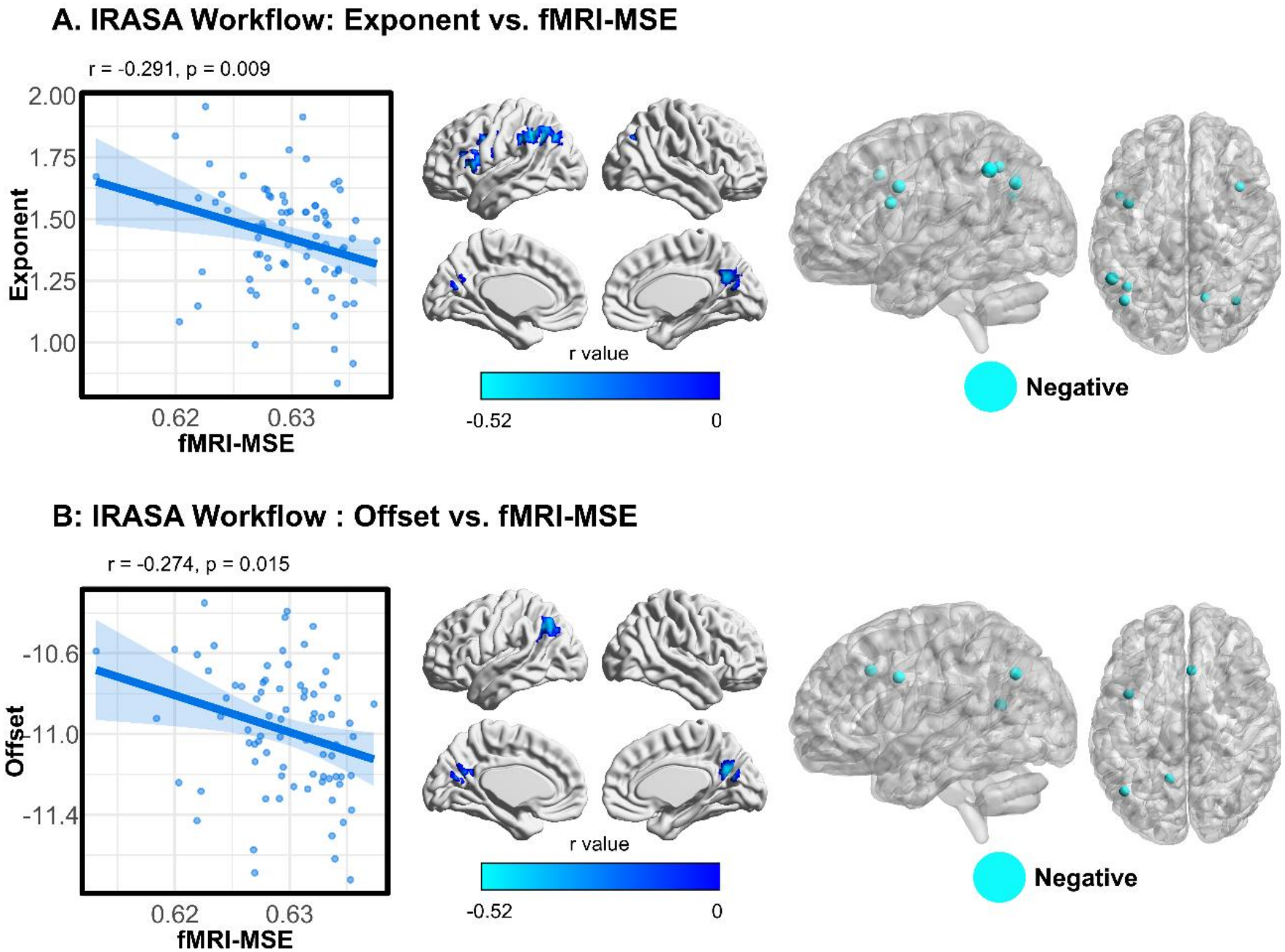
Associations between aperiodic parameters derived from the IRASA workflow and fMRI-MSE. Panel A illustrates whole-brain, voxel-level, and ROI-level associations for the IRASA aperiodic exponent, and panel B presents corresponding results for the IRASA aperiodic offset. Scatter plots show whole-brain correlations. Significant voxel-wise clusters and ROIs in the frontoparietal control, default mode, and salience networks are visualized on the brain surface. Pearson correlation coefficients (r) and p-values are reported for each whole-brain association.

Voxel-wise analyses revealed spatially differentiated associations. For FOOOF, negative correlations between the aperiodic exponent and fMRI-MSE were identified in the inferior parietal lobule and precuneus, while offset was negatively associated with fMRI-MSE in the precuneus and angular gyrus(Figure 3; Table S5). For IRASA, negative associations involving the exponent were observed in the inferior parietal lobule, inferior frontal gyrus, and precuneus, whereas offset was negatively associated with fMRI-MSE in the angular gyrus and precuneus (Table S5). ROI-level analyses additionally identified associations in the frontoparietal control, default mode, and salience networks (Figure 4; Table S6).

### Conventional BOLD measures and sensitivity analyses

Associations with conventional BOLD measures were less consistent at the whole-brain level. A notable finding was the relative specificity of the observed cross-modal relationships. Neither EEG-derived aperiodic parameters nor EEG-MSE showed reliable whole-brain associations with SD, MSSD, mean BOLD signal, ALFF, fALFF, ReHo or scale-free properties in either workflow, whereas associations with fMRI-MSE were observed consistently across both EEG workflows. Some regional associations were nevertheless identified in voxel-wise and ROI-level analyses (see SI for details; Figures S1-S2).

Sensitivity analyses using PCA-derived fMRI components and measures averaged across the four fMRI runs showed patterns broadly consistent with the principal findings. In particular, the negative associations between aperiodic parameters and fMRI-MSE and the positive associations between EEG-MSE and fMRI-MSE were generally retained (see SI for full sensitivity analyses; Figures S3-S7).

## Discussion

The present findings reveal systematic convergence between spectral and entropy-based descriptions of spontaneous brain activity. Measures derived from different analytical domains showed robust relationships within EEG recordings and meaningful correspondence across EEG and fMRI. Importantly, these relationships were observed across two distinct approaches to estimating aperiodic activity and were more consistent for entropy-based measures than for conventional indices of BOLD amplitude, variability, or synchrony. Together, the findings suggest that aperiodic spectral parameters and multiscale entropy do not merely provide alternative descriptions of spontaneous neural activity, but partially converge on a common aspect of intrinsic brain organization.

### Aperiodic EEG activity and multiscale entropy

The strongest associations in the present study were observed between EEG-derived aperiodic parameters and EEG-MSE. Across both preprocessing workflows, higher aperiodic exponents were associated with lower MSE. This relationship was evident for both FOOOF and IRASA, suggesting that it was not restricted to one particular approach to estimating the aperiodic component of the EEG power spectrum. A similar pattern was observed for the aperiodic offset.

These findings are relevant because the aperiodic exponent and MSE characterize different properties of a signal. The exponent describes the frequency-dependent scaling of spectral power, whereas MSE quantifies the temporal regularity or irregularity of a signal across multiple coarse-graining scales (9, 10). Their association therefore suggests that spectral properties of spontaneous EEG activity covary with its temporal organization. However, the two measures should not be considered interchangeable. Aperiodic parameterization and entropy analysis operate in different analytical domains and rely on different assumptions about signal structure.

The observed associations also require cautious interpretation. In particular, the relationship between the measures indicates substantial shared variance. Thus, the results do not establish that aperiodic activity and temporal entropy represent independent aspects of neural dynamics, nor do they establish a directional or causal relationship between them. Rather, they demonstrate that frequency-domain and time-domain descriptions of spontaneous EEG activity are closely related in this sample. This interpretation is consistent with the broader methodological literature emphasizing that aperiodic parameterization provides a specific characterization of spectral properties that should not be equated with a comprehensive description of neural dynamics (7, 8).

Importantly, MSE is not a direct measure of aperiodic activity. It quantifies the regularity or irregularity of a time series across temporal scales, and its values can be influenced by spectral characteristics and other signal properties. Consequently, the observed associations should be understood as evidence of an empirical relationship between two complementary descriptions of EEG activity, rather than proof that either measure provides a direct mechanistic explanation of the other.

### Toward a common description of spontaneous brain dynamics

A broader implication of the present findings concerns the growing number of measures that have been proposed to characterize spontaneous brain activity. Aperiodic exponents, multiscale entropy, signal variability, scale-free activity, and long-range temporal correlations are often treated as distinct constructs and interpreted within separate conceptual frameworks. The strong associations observed here suggest that at least some of these measures may capture overlapping aspects of a common organizational property of neural activity. Importantly, the present data do not identify that property and do not establish a specific biological mechanism. It may reflect temporal persistence, the balance between regularity and variability, multiscale information integration, or another characteristic of large-scale neural organization. Regardless of the exact mechanism, the present results indicate that frequency-domain and time-domain measures are better understood as partially convergent perspectives on spontaneous brain dynamics than as entirely independent descriptions.

### Cross-modal associations between EEG and fMRI entropy

A second important finding was the positive association between EEG-MSE and fMRI-MSE. This relationship was evident at the whole-brain level and in selected regions, including the frontoparietal control network. Voxel-level analyses further identified associations in the inferior parietal lobule and precuneus.

These results suggest that individual differences in the temporal complexity of spontaneous neural activity are related across electrophysiological and hemodynamic measurements. EEG and fMRI provide fundamentally different representations of brain activity: EEG captures electrical activity with high temporal resolution, whereas BOLD signals reflect slower hemodynamic responses. Nevertheless, the positive associations between their respective entropy measures indicate that some individual differences in temporal signal organization may be expressed across both modalities.

This interpretation should remain cautious. EEG-MSE and fMRI-MSE are calculated from signals with substantially different temporal resolutions and physiological characteristics. Moreover, the temporal scales represented by the two measurements are not directly equivalent. The present findings therefore do not demonstrate that EEG and BOLD entropy reflect an identical underlying process. Instead, they provide evidence that individual differences in the temporal organization of spontaneous brain activity can be detected across electrophysiological and hemodynamic domains despite major differences in temporal scale and measurement principles.

### Relationships between aperiodic EEG measures and regional brain dynamics

The associations between aperiodic EEG parameters and fMRI-MSE were also spatially differentiated. At the voxel level, negative associations were observed in regions including the precuneus, inferior parietal lobule, angular gyrus, and inferior frontal gyrus. At the ROI level, associations were identified in selected regions belonging to the default mode, frontoparietal control, and salience networks. These findings suggest that the relationship between electrophysiological aperiodic properties and hemodynamic temporal complexity is not spatially uniform.

The involvement of regions within the default mode and frontoparietal systems is noteworthy because these regions participate in distributed functional organization and large-scale information integration (17–19). However, the present analyses do not establish that these networks as a whole share a common mechanism or that they perform a specific cognitive-control function. The observed effects concern particular voxels and atlas-defined regions, and should therefore be interpreted at the regional rather than the whole-network level.

The spatial findings also complement previous work showing that intrinsic BOLD variability is organized across large-scale brain systems and is associated with biological properties of the cortex (20–22). In the present study, the regional associations between EEG-derived measures and fMRI-MSE extend this perspective by showing that individual differences in electrophysiological signal characteristics are related to the temporal complexity of spontaneous BOLD activity in selected brain regions.

### Aperiodic activity in relation to conventional measures of BOLD signal properties

Perhaps the most informative contrast emerged from the relative absence of whole-brain associations between EEG-derived measures and conventional BOLD metrics such as SD, MSSD, ALFF, fALFF, and ReHo. This pattern suggests that the observed cross-modal relationships are not reducible to generic differences in signal amplitude, variance, or local synchrony. Rather, the findings point toward a degree of specificity for entropy-based descriptions of spontaneous brain activity. Nevertheless, these measures are not necessarily independent, and their associations may depend on preprocessing decisions and spatial aggregation. The present findings therefore support a differentiated description of spontaneous BOLD activity rather than a strict separation between variability, amplitude, and complexity.

### Robustness and limitations

The use of two EEG preprocessing and parameterization workflows allowed us to examine the consistency of the observed associations across analytical approaches. The broadly convergent results obtained with FOOOF and IRASA indicate that the principal relationships between aperiodic EEG parameters, EEG-MSE, and fMRI-MSE were not restricted to a single processing approach. However, because both workflows were applied to the same participants and underlying EEG recordings, they should not be considered independent replications. Their convergence is better interpreted as evidence of analytical consistency within the present dataset.

Several limitations should also be considered. First, the study was based on resting-state recordings and a correlational design. It therefore cannot establish causal relationships between aperiodic activity and entropy or determine whether changes in one measure precede changes in the other. Future experimental and longitudinal studies combining EEG and fMRI will be needed to investigate the functional significance and directionality of these relationships. Second, MSE estimates are sensitive to signal characteristics and analytical parameters, including embedding dimension, tolerance, and the temporal scales examined. Future work should compare alternative entropy measures and assess the extent to which the present associations generalize across different analytical procedures. Future studies should also determine whether the convergence observed here extends to additional candidate indicators of neural complexity, including long-range temporal correlations and alternative measures of scale-free dynamics. Finally, the temporal and physiological properties of EEG and BOLD signals differ substantially, and cross-modal associations should not be interpreted as evidence that both measures capture an identical underlying process.

## Conclusion

In conclusion, the present findings demonstrate robust relationships between spectral aperiodicity and multiscale entropy within EEG recordings and reveal corresponding associations across EEG and fMRI. The results indicate that measures derived from different analytical traditions share substantial information about the organization of spontaneous brain dynamics while remaining non-identical descriptors of neural signals. More broadly, the findings support the possibility that diverse indicators of neural complexity converge on common organizational principles of intrinsic brain activity, providing a framework for integrating frequency-domain and time-domain approaches in cognitive and systems neuroscience.

## Acknowledgments

The study was funded by the “One case, one policy” grant from Shandong Province (China) awarded to BH and by Shandong Provincial Natural Science Foundation (Youth Program ZR2023QC226) awarded to JG.

## Data Availability Statement

All data can be obtained from Jiahui Chen upon reasonable request.

