## Supplement for "Cross-Modal Correspondence between Spectral Aperiodicity and Temporal Complexity in Spontaneous Brain Activity"

Bernhard Hommel
Email: bh@bhommel.onmicrosoft.com

### Supplementary Information Text

#### Materials and Methods

##### EEG data processing and parameterization of spectral data

For the FOOOF workflow, raw data were downsampled to 256 Hz, followed by 0.1–50 Hz bandpass filtering, 50 Hz notch filtering, and artifact rejection (eye movements/muscle activity) combining visual inspection and independent component analysis. Bad channels were interpolated using spherical interpolation, and data were re-referenced to the global average. The data were segmented into 1000-ms epochs. Aperiodic component analysis was conducted using the FOOOF toolbox (v1.0.0; https://github.com/fooof-tools/fooof) implemented in Python. Power spectra were fitted in the 3–40 Hz range (constraints: peak width 2–8 Hz, maximum number of peaks 8, minimum peak amplitude 0.05 $\mu V^2/Hz$). After separating periodic oscillatory components, the aperiodic exponent and offset were extracted as primary metrics. To mitigate spatial heterogeneity, we adopted a global averaging strategy: the global mean aperiodic exponent and offset across all 64 electrodes were computed for subsequent analyses. Model fit were excellent (mean $R^2 > 0.94$), and all participants retained adequate valid data after artifact rejection to ensure result reliability. The preprocessed time series from this workflow were also used for EEG-MSE calculation.

For the IRASA workflow, data underwent a distinct preprocessing sequence in BrainVision Analyzer. First, channels with poor signal quality were identified via visual inspection and interpolated. The data were bandpass-filtered from 0.5 to 50 Hz. Visually contaminated segments were flagged during initial screening, and independent component analysis was subsequently applied to facilitate artifact identification and rejection. A second round of semi-automatic artifact detection used the following criteria: (1) voltage gradient exceeding 50 μV/ms; (2) peak-to-peak amplitude difference exceeding 200 μV within a 200-ms window; (3) amplitude exceeding ±200 μV; and (4) signal amplitude below 0.5 μV within a 100-ms window. For each detected artifact, the 200-ms intervals preceding and following the event were also marked as bad segments. The cleaned data were re-referenced to the average of selected scalp channels, with the original implicit reference electrode FCz included in this reference computation. This new reference was applied only to the selected EEG channels, while the remaining channels were left unreferenced. Continuous 500 Hz resting-state signals were segmented into non-overlapping 30-s epochs per channel. Within the 3–40 Hz frequency range, power spectral density was decomposed into periodic and aperiodic components, with no additional threshold imposed during resampling (thresh = 0). The aperiodic power spectrum was fitted using linear regression in log log space; the absolute slope value was taken as the aperiodic exponent, and the regression intercept as the offset. Epochs yielding exponents outside the 0.5–3.0 range were discarded to exclude extreme values arising from residual artifacts or poor model fits. We first computed the median exponent and offset across valid epochs at the channel level, then averaged these channel-wise values across all 64 electrodes to derive the final IRASA metrics. The preprocessed time series from this workflow were also used for EEG-MSE calculation.

##### MRI data acquisition and preprocessing

Resting-state fMRI data preprocessing was done using DPARSF (http://rfmri.org/DPARSF), a MATLAB toolbox for pipeline processing and analysis. The preprocessing steps were as follows: Slice timing correction and realignment were first applied. Head motion was evaluated using FD, and the average FD of all participants was less than 0.2 mm. Individual T1-weighted images were co-registered with the mean functional image and then segmented into gray matter, white matter, and cerebrospinal fluid. Transformations from individual native space to MNI space were calculated using the DARTEL tool and functional images were resampled with a resolution of $3 \times 3 \times 3$ $mm^3$. Multiple nuisance variables (including white matter signal, cerebrospinal fluid signal, and global mean signal) were regressed out using multiple linear regression. A temporal band-pass filter (0.01-0.10 Hz) was applied to the data. Notably, this filtering step is optional and may be omitted prior to the calculation of scale-free exponents . Finally, spatial smoothing was performed with a 6 mm full-width at half-maximum (FWHM) Gaussian kernel. It should be noted that smoothing is also optional and can be skipped before computing ReHo.

##### Calculation of Resting-state BOLD signal variability

##### SD, MSSD, and Mean of the BOLD Signal

We calculated the SD of the BOLD signal for each voxel of each participant. We estimated the variability of the time course in each voxel using the MSSD. For each voxel of each participant, we calculated the differences between BOLD signals at successive time points, then took the square root of the average of all these differences across the entire time series (1, 2). We also calculated the mean BOLD signal for each voxel of each participant.

##### ALFF, fALFF, and ReHo

We calculated the ALFF, fALFF, and ReHo using the DPARSF software. For each voxel, ALFF was defined as the square root of the averaged power within the low frequency range (0.01-0.1 Hz). fALFF was then obtained by computing the ratio of this low frequency power to the total spectral power across the entire frequency range. ReHo was calculated using Kendall’s coefficient of concordance based on the time series of each voxel with its 27 nearest neighbors (3).

##### Scale-free properties

We assessed scale-free properties of the BOLD signal for each voxel. Notably, band-pass filtering was omitted during preprocessing for this analysis to preserve the signal’s intrinsic scale-free dynamics. For all analyses, the power spectral density (PSD) was estimated using direct fast Fourier transform (FFT): a two-sided spectrum was first computed, then converted to a one-sided spectrum with energy correction for real-valued signals. We focused on the frequency band of 0.01-0.1 Hz. The PSD and frequency values were log-transformed, and linear regression was fitted to the log-log data. The negative slope of the regression line was defined as the scale-free exponent ($\beta$).

##### Dynamic Functional Connectivity

The analysis of dynamic parameters was based on the Power264 brain atlas, using a sliding time window approach to calculate whole-brain dynamic Functional Connectivity (FC) (4). The dynamic FC analysis process was implemented using the dynamic FC network toolbox in the Group ICA of fMRI Toolbox (GIFT; mialab.mrn.org/software/gift/) (5). The window size was set to 30 TRs (45 s), as a time span of 30-60 s is considered to be sufficiently ideal (6, 7). The Gaussian value was set to 3 TRs, with a step size of 1 TR, yielding 150 windows. For each window, dynamic FC between brain regions was estimated using an inverse covariance matrix with L1-norm regularization, repeated 10 times to enhance sparsity in the estimates. Finally, the mean and coefficient of variation (CV) of dynamic FC were calculated for ROI level analysis.

#### Sensitivity Analysis

To verify the robustness of the results, we conducted principal component analysis (PCA) for dimension reduction on eight fMRI metrics, including SD BOLD, MSSD BOLD, mean BOLD, ALFF, fALFF, ReHo, MSE, and scale-free exponent, separately at the voxel, ROI, and whole-brain levels (Tables S1-S3). After extracting the core principal components, we performed identical statistical analyses with the same correction procedures as those used in the primary analyses. To verify the robustness of the results, we calculated the fMRI metrics for each of the four runs separately, then averaged these metrics, and subsequently performed identical statistical analyses with the same correction procedures as those used in the primary analyses.

#### Results

##### Conventional BOLD measures and sensitivity analyses

Voxel-wise correlation analyses identified spatially specific associations between global EEG metrics and voxel level BOLD signal variability. For the FOOOF workflow: the global FOOOF-derived exponent showed significant positive correlations with scale-free exponents in the precuneus. For the IRASA workflow: the global IRASA-derived exponent displayed significant positive correlations with MSSD BOLD, and scale-free exponents in the precuneus. The global IRASA-derived offset was positively correlated with SD BOLD, MSSD BOLD and ALFF in the precuneus. Furthermore, offset showed positive correlations with scale-free exponents in both the precuneus and superior parietal lobule (Figure S1; Table S5). Brain region labels were defined according to the AAL116 template (8). No significant associations with conventional BOLD measures were found in the remaining voxel-wise analyses.

ROI-wise correlation analyses revealed network-specific associations between global EEG metrics and ROI level BOLD signal variability. For the IRASA workflow: the global IRASA-derived exponent displayed significant positive correlations with mean BOLD in the default mode network and negative correlations with mean BOLD in the somatomotor network. Moreover, IRASA-workflow EEG-MSE showed significant negative correlations with SD BOLD in the frontoparietal control network (Figure S2,

Table S6). No significant associations with conventional BOLD measures were found in the remaining ROI-wise analyses.

Sensitivity analyses using PCA-derived fMRI components and measures averaged across the four fMRI runs showed patterns broadly consistent with the principal findings (Figure S3-S7). Sensitivity analysis revealed trends consistent with the main analyses. In PCA-based analyses, voxel-wise results showed significant positive correlations of global FOOOF-derived exponent, IRASA-derived exponent, and IRASA-derived offset with principal components dominated by scale-free exponents in the precuneus. Additionally, both IRASA-derived exponent and offset were significantly positively correlated with components mainly contributed by SD, MSSD BOLD and ALFF in the precuneus. IRASA-workflow EEG-MSE was negatively associated with components primarily loaded by scale-free exponents in the precuneus (Figure S3). At the ROI level, the global IRASA-derived exponent showed significant positive correlations with principal components dominated by mean BOLD in the default mode network, as well as negative correlations in the somatomotor network. Moreover, the IRASA-derived exponent was significantly positively correlated with principal components dominated by scale-free exponents in the default mode network. The IRASA-derived offset was positively associated with components primarily loaded by SD, MSSD BOLD, and ALFF in the default mode network. IRASA-workflow EEG-MSE was negatively associated with components primarily loaded by SD, MSSD BOLD, and ALFF in the default mode network (Figure S4).

In mean metric-driven analyses, consistent trends were observed relative to the main analyses. At the whole-brain level, both aperiodic exponent and offset derived from FOOOF and IRASA workflows were significantly negatively correlated with fMRI-MSE. Both FOOOF-workflow EEG-MSE and IRASA-workflow EEG-MSE were also significantly positively correlated with fMRI-MSE (Figure S5). At the voxel level, the IRASA-derived offset exhibited significant negative correlations with fMRI-MSE in the angular gyrus. FOOOF-workflow EEG-MSE was significantly negatively correlated with BOLD SD, BOLD MSSD, and ALFF in the superior frontal gyrus. IRASA-workflow EEG-MSE was also significantly negatively correlated with BOLD SD, BOLD MSSD, and ALFF in the angular gyrus and superior frontal gyrus (Figure S6). At the ROI level, the global IRASA-derived offset was also negatively associated with fMRI-MSE across the frontoparietal control, default mode, and salience networks (Figure S7).

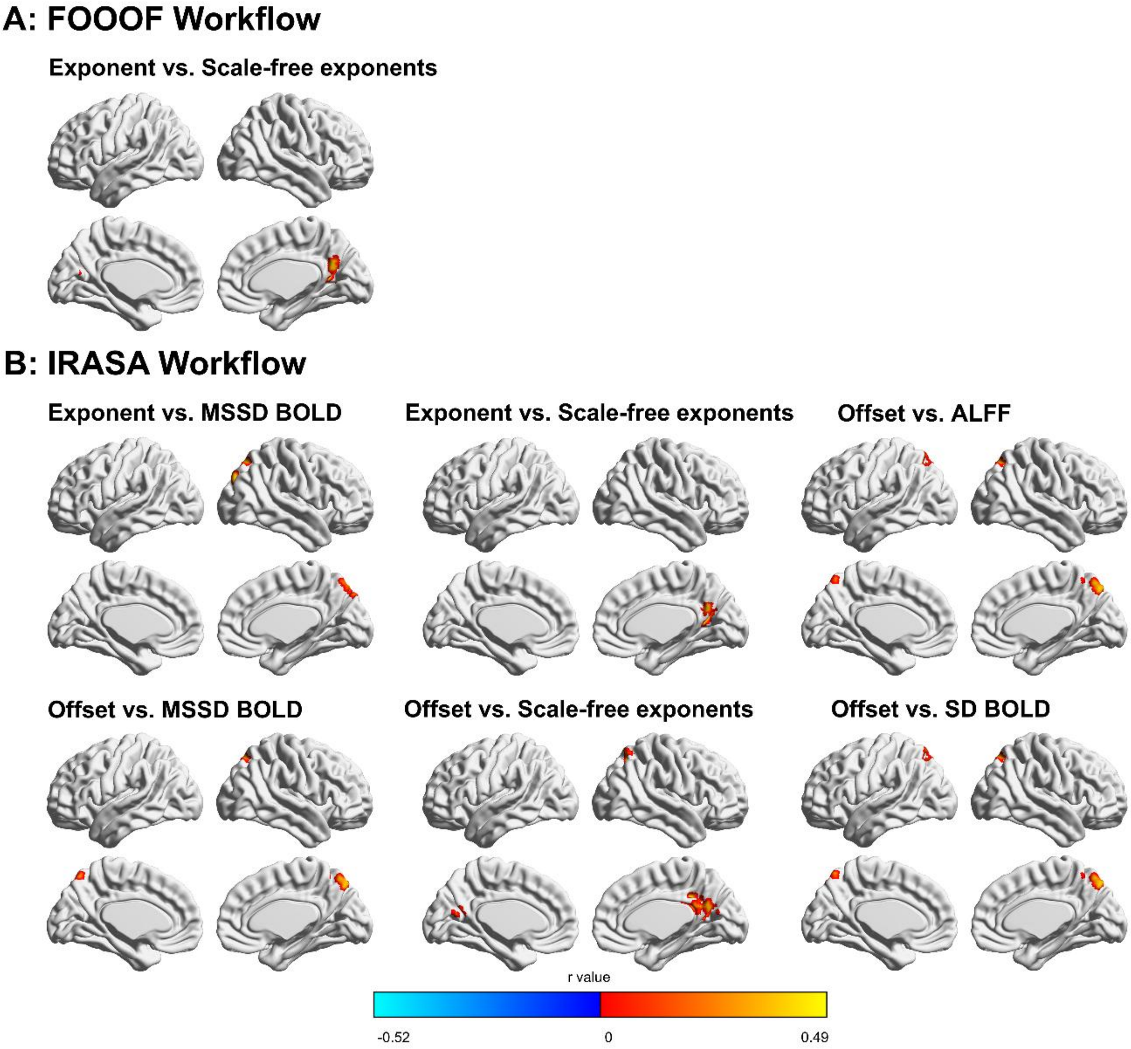


**Fig. S1. Associations with conventional BOLD measures in voxel-wise analyses.**

Panel A illustrates voxel-level associations for the FOOOF workflow, and panel B presents results for the IRASA workflow. Significant voxel-wise clusters are visualized on the brain surface.

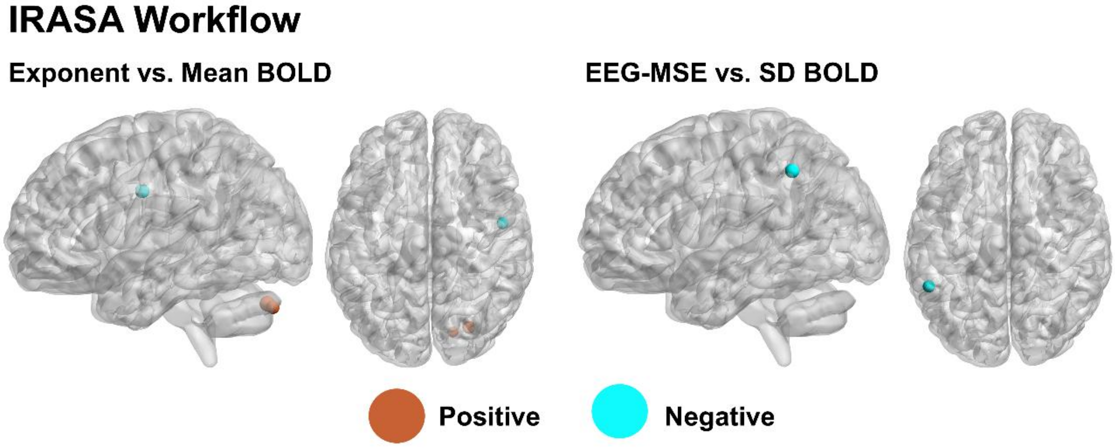



**Fig. S2. Associations with conventional BOLD measures in ROI-level analyses.**

Figure illustrates ROI-level associations for the IRASA workflow. Significant ROIs are visualized on the brain surface.

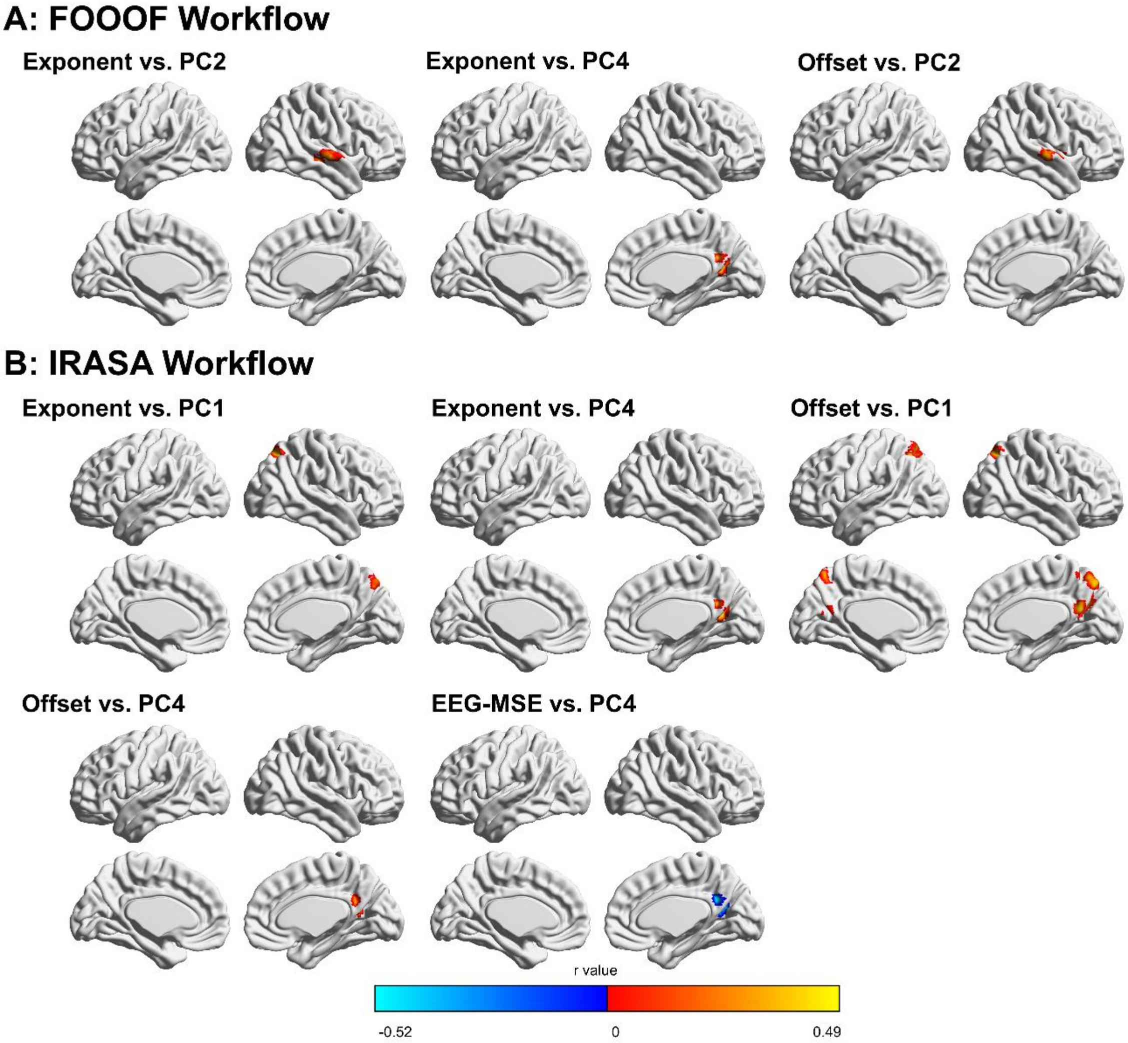


**Fig. S3. Associations with PCA measures in voxel-wise analyses.**

Panel A illustrates voxel-level associations for the FOOOF workflow, and panel B presents results for the IRASA workflow. Significant voxel-wise clusters are visualized on the brain surface.

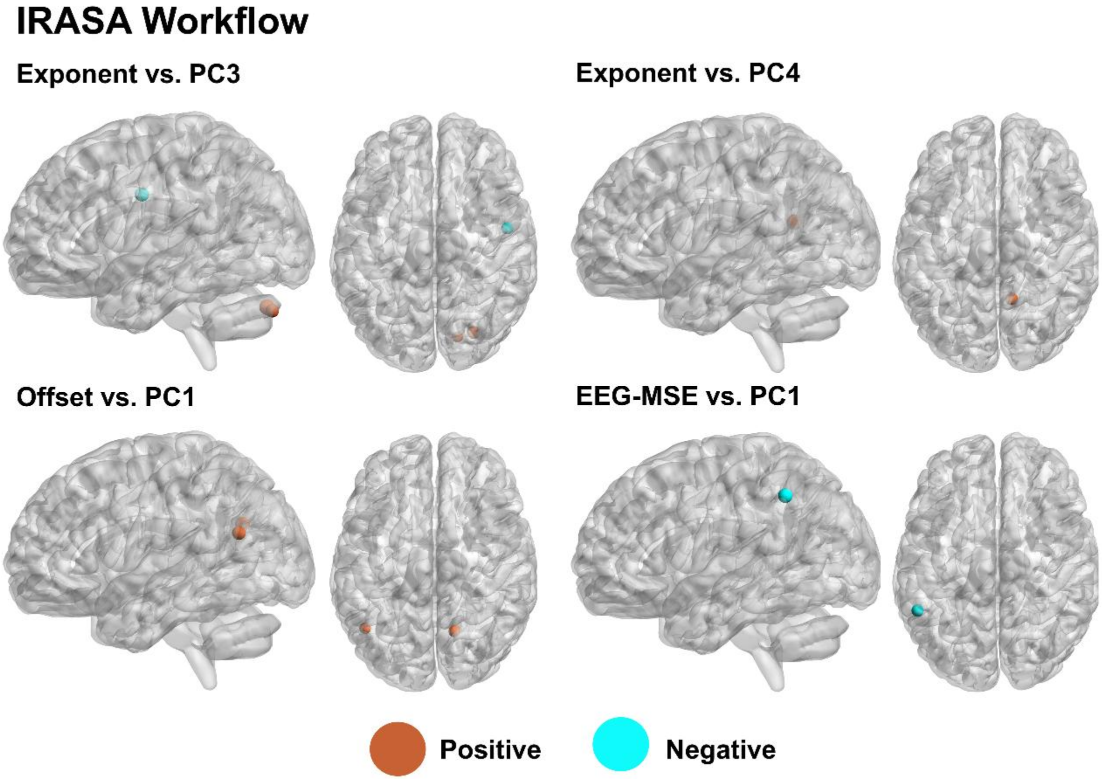



**Fig. S4. Associations with PCA measures in ROI-level analyses.**

Figure illustrates ROI-level associations for the IRASA workflow. Significant ROIs are visualized on the brain surface.

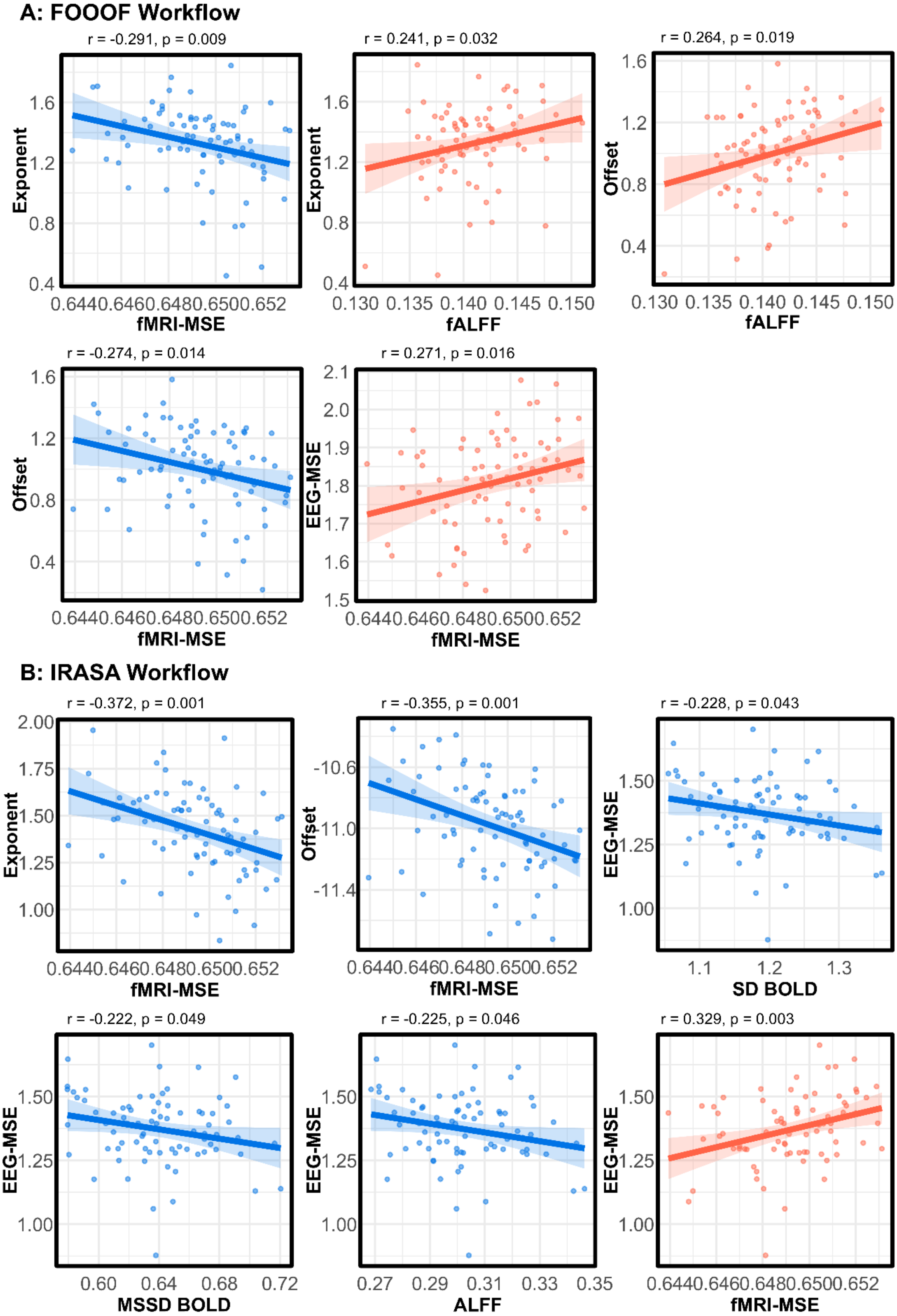


**Fig. S5. Associations with mean all-runs measures in whole-brain analyses.**

Scatter plots show whole-brain correlations. Panel A illustrates whole-brain associations for the FOOOF workflow, and panel B presents results for the IRASA workflow. Pearson correlation coefficients (r) and p-values are reported for each whole-brain association.

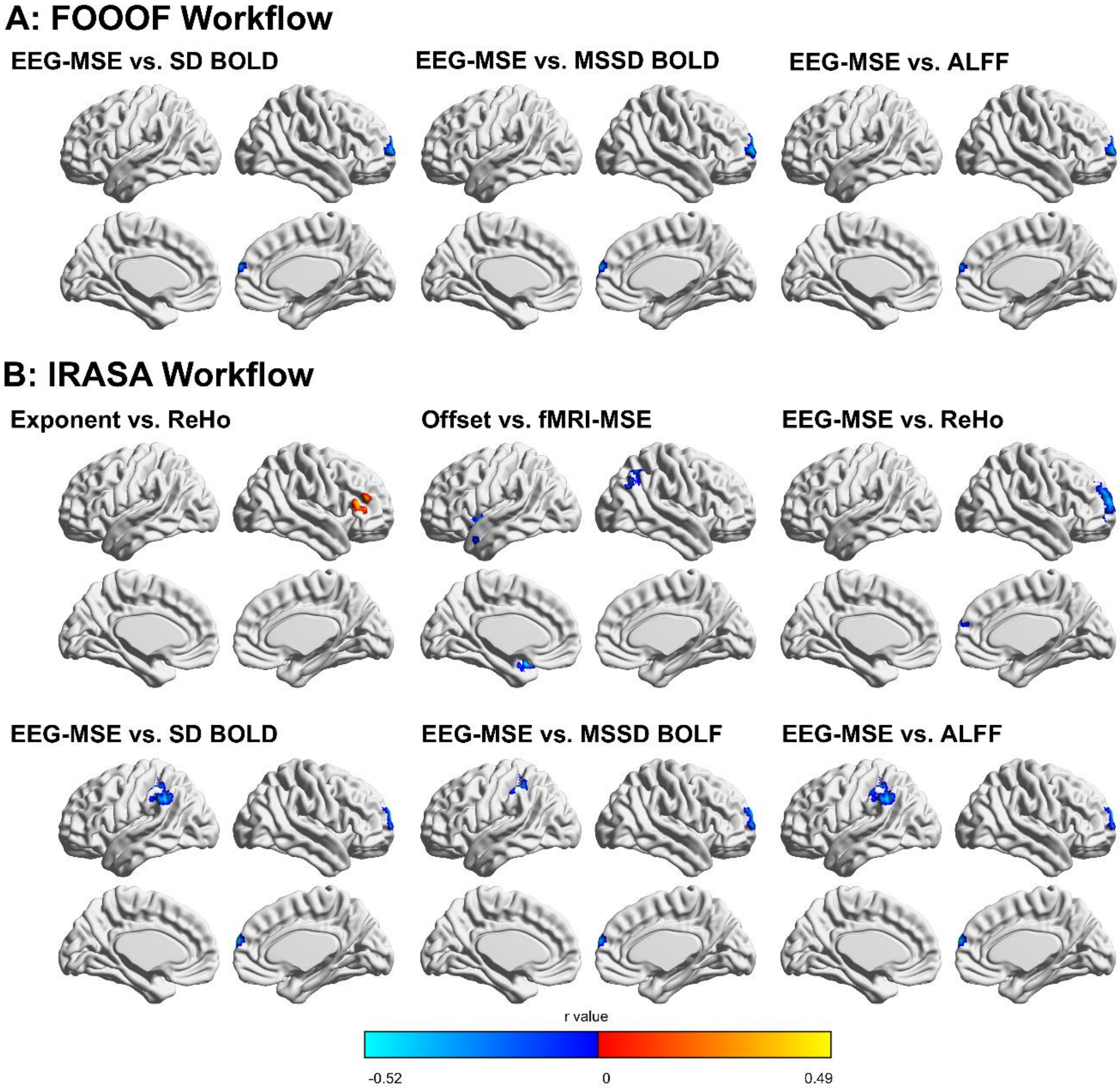



**Fig. S6. Associations with mean all-runs measures in voxel-wise analyses.**

Panel A illustrates voxel-level associations for the FOOOF workflow, and panel B presents results for the IRASA workflow. Significant voxel-wise clusters are visualized on the brain surface.

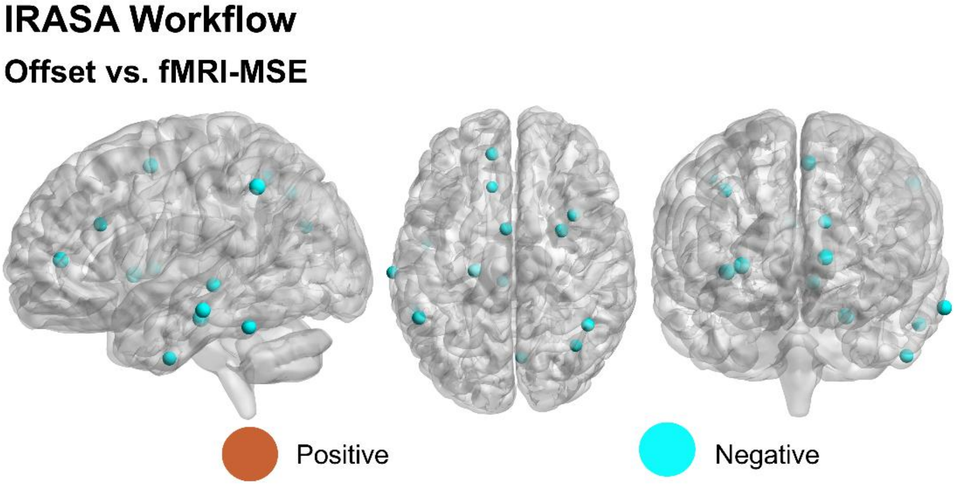


**Fig. S7. Associations with mean all-runs measures in ROI-level analyses.**

Figure illustrates ROI-level associations for the IRASA workflow. Significant ROIs are visualized on the brain surface.

**Table S1. Coefficients, eigenvalues, explained variance, and cumulative variance of PCs derived from PCA at voxel level.**

| Component | PC1 | PC2 | PC3 | PC4 | PC5 | PC6 | PC7 | PC8 |
|---|---|---|---|---|---|---|---|---|
| Coeff (SD BOLD) | 0.45 | -0.15 | 0.00 | -0.30 | -0.04 | -0.04 | -0.56 | -0.61 |
| Coeff (MSSD BOLD) | 0.43 | -0.12 | 0.01 | -0.42 | 0.08 | -0.09 | 0.76 | -0.16 |
| Coeff (Mean BOLD) | 0.00 | -0.01 | 1.00 | 0.02 | -0.01 | 0.00 | 0.00 | 0.00 |
| Coeff (ALFF) | 0.44 | -0.14 | 0.00 | -0.31 | -0.02 | -0.04 | -0.28 | 0.78 |
| Coeff (fALFF) | 0.37 | 0.48 | 0.00 | 0.14 | -0.12 | 0.77 | 0.05 | -0.01 |
| Coeff (ReHo) | 0.38 | 0.05 | -0.01 | 0.52 | 0.74 | -0.20 | -0.03 | 0.00 |
| Coeff (MSE) | 0.03 | 0.83 | 0.01 | -0.20 | -0.07 | -0.51 | -0.05 | 0.01 |
| Coeff (Scale-free feature) | 0.37 | -0.12 | -0.02 | 0.56 | -0.65 | -0.31 | 0.11 | -0.01 |
| Eigenvalue | 4.54 | 1.36 | 1.00 | 0.76 | 0.26 | 0.07 | 0.00 | 0.00 |
| Variance (%) | 56.81 | 17.04 | 12.50 | 9.46 | 3.26 | 0.87 | 0.06 | 0.00 |
| Cumulative variance (%) | 56.81 | 73.85 | 86.35 | 95.81 | 99.07 | 99.94 | 100.00 | 100.00 |

Note: Coeff is used as abbreviation for Coefficient; variance and cumulative variance are expressed as percentages (%).

**Table S2. Coefficients, eigenvalues, explained variance, and cumulative variance of PCs derived from PCA at ROI level.**

| Component | PC1 | PC2 | PC3 | PC4 | PC5 | PC6 | PC7 | PC8 |
| --- | --- | --- | --- | --- | --- | --- | --- | --- |
| Coeff (SD BOLD) | 0.44 | -0.11 | 0.00 | -0.31 | -0.05 | -0.08 | -0.57 | -0.60 |
| Coeff (MSSD BOLD) | 0.43 | -0.07 | 0.01 | -0.43 | 0.08 | -0.09 | 0.76 | -0.18 |
| Coeff (Mean BOLD) | 0.00 | 0.00 | 1.00 | 0.02 | -0.01 | -0.01 | 0.00 | 0.00 |
| Coeff (ALFF) | 0.44 | -0.11 | 0.01 | -0.32 | -0.03 | -0.07 | -0.27 | 0.78 |
| Coeff (fALFF) | 0.38 | 0.43 | 0.00 | 0.19 | -0.12 | 0.79 | 0.03 | -0.01 |
| Coeff (ReHo) | 0.38 | 0.10 | 0.00 | 0.50 | 0.73 | -0.24 | -0.03 | 0.00 |
| Coeff (MSE) | 0.01 | 0.85 | 0.00 | -0.11 | -0.20 | -0.47 | -0.02 | 0.00 |
| Coeff (Scale-free feature) | 0.36 | -0.23 | -0.02 | 0.57 | -0.63 | -0.29 | 0.12 | -0.01 |
| Eigenvalue | 4.67 | 1.32 | 1.00 | 0.66 | 0.26 | 0.07 | 0.00 | 0.00 |
| Variance (%) | 58.39 | 16.56 | 12.50 | 8.29 | 3.30 | 0.91 | 0.05 | 0.00 |
| Cumulative variance (%) | 58.39 | 74.95 | 87.45 | 95.74 | 99.04 | 99.95 | 100.00 | 100.00 |

Note: Coeff is used as abbreviation for Coefficient; variance and cumulative variance are expressed as percentages (%).

**Table S3. Coefficients, eigenvalues, explained variance, and cumulative variance of PCs derived from PCA at whole-brain level.**

| Component | PC1 | PC2 | PC3 | PC4 | PC5 | PC6 | PC7 | PC8 |
|---|---|---|---|---|---|---|---|---|
| Coeff (SD BOLD) | 0.42 | 0.12 | 0.07 | -0.26 | -0.02 | 0.20 | -0.57 | -0.60 |
| Coeff (MSSD BOLD) | 0.40 | 0.24 | 0.19 | -0.39 | 0.07 | 0.09 | 0.74 | -0.16 |
| Coeff (Mean BOLD) | -0.10 | 0.79 | -0.57 | 0.14 | 0.11 | 0.09 | -0.01 | 0.00 |
| Coeff (ALFF) | 0.42 | 0.15 | 0.09 | -0.27 | 0.00 | 0.17 | -0.29 | 0.78 |
| Coeff (fALFF) | 0.38 | 0.22 | 0.12 | 0.37 | -0.60 | -0.55 | 0.01 | -0.01 |
| Coeff (ReHo) | 0.36 | 0.02 | 0.25 | 0.63 | 0.64 | 0.03 | 0.01 | 0.00 |
| Coeff (MSE) | -0.31 | 0.33 | 0.59 | 0.24 | -0.32 | 0.54 | 0.00 | 0.00 |
| Coeff (Scale-free feature) | 0.33 | -0.36 | -0.45 | 0.31 | -0.34 | 0.56 | 0.18 | 0.00 |
| Eigenvalue | 5.26 | 1.10 | 0.78 | 0.47 | 0.23 | 0.17 | 0.00 | 0.00 |
| Variance (%) | 65.76 | 13.71 | 9.72 | 5.83 | 2.87 | 2.09 | 0.03 | 0.00 |
| Cumulative variance (%) | 65.76 | 79.47 | 89.19 | 95.02 | 97.89 | 99.98 | 100.00 | 100.00 |

Note: Coeff is used as abbreviation for Coefficient; variance and cumulative variance are expressed as percentages (%).

**Table S4. Associations with all measures in whole-brain analyses.**

| fMRI Metrics/FOOOF Workflows | Exponent | | Offset | | EEG-MSE | |
| --- | --- | --- | --- | --- | --- | --- |
| | r | p | r | p | r | p |
| SD BOLD | 0.143 | 0.209 | 0.148 | 0.194 | -0.110 | 0.336 |
| MSSD BOLD | 0.141 | 0.214 | 0.153 | 0.179 | -0.113 | 0.322 |
| Mean BOLD | 0.032 | 0.779 | 0.040 | 0.725 | 0.049 | 0.670 |
| ALFF | 0.141 | 0.215 | 0.147 | 0.197 | -0.108 | 0.341 |
| fALFF | 0.188 | 0.097 | 0.136 | 0.233 | -0.123 | 0.281 |
| ReHo | 0.147 | 0.196 | 0.109 | 0.339 | -0.144 | 0.206 |
| **fMRI-MSE** | **-0.268** | **0.017** | **-0.240** | **0.033** | **0.253** | **0.025** |
| Scale-free features | 0.092 | 0.422 | 0.082 | 0.470 | -0.035 | 0.757 |
| fMRI Metrics/IRASA Workflows | Exponent | | Offset | | EEG-MSE | |
| | r | p | r | p | r | p |
| SD BOLD | 0.159 | 0.161 | 0.176 | 0.121 | -0.141 | 0.216 |
| MSSD BOLD | 0.149 | 0.191 | 0.164 | 0.147 | -0.147 | 0.196 |
| Mean BOLD | -0.004 | 0.971 | -0.022 | 0.850 | 0.026 | 0.822 |
| ALFF | 0.157 | 0.166 | 0.174 | 0.125 | -0.141 | 0.215 |
| fALFF | 0.205 | 0.070 | 0.179 | 0.115 | -0.144 | 0.206 |
| ReHo | 0.171 | 0.131 | 0.158 | 0.165 | -0.149 | 0.191 |
| **fMRI-MSE** | **-0.291** | **0.009** | **-0.274** | **0.015** | **0.241** | **0.033** |
| Scale-free features | 0.140 | 0.218 | 0.171 | 0.133 | -0.041 | 0.717 |

Note: SD, standard deviation; MSSD, mean squared successive difference; ALFF, amplitude of low-frequency fluctuation; ReHo, regional homogeneity; MSE, multiscale entropy. $p < 0.05$, boldface.

**Table S5. Associations with all measures in voxel-wise analyses.**

| FOOOF Workflow | fMRI Variability Metrics | Brain regions | Peak MNI coordinate (x, y, z) | voxels | r |
| --- | --- | --- | --- | --- | --- |
| FOOOF exponent | fMRI-MSE | Inferior Parietal Lobule | -48, -51, 42 | 127 | -0.428 |
| | | Precuneus | 3, -60, 30 | 81 | -0.493 |
| | Scale-free exponents | Precuneus | 6, -60, 24 | 86 | 0.490 |
| FOOOF offset | fMRI-MSE | Precuneus | 3, -60, 30 | 104 | -0.517 |
| | | Angular Gyrus | -36, -57, 18 | 93 | -0.454 |
| EEG-MSE | fMRI-MSE | Inferior Parietal Lobule | -54, -51, 42 | 158 | 0.468 |
| IRASA Workflow | fMRI Variability Metrics | Brain regions | Peak MNI coordinate (x, y, z) | voxels | r |
| IRASA exponent | fMRI-MSE | Inferior Parietal Lobule | -51, -48, 45 | 285 | -0.496 |
| | | Inferior Frontal Gyrus | -45, 3, 24 | 215 | -0.477 |
| | | Precuneus | 3, -60, 30 | 167 | -0.489 |
| | MSSD BOLD | Precuneus | 3, -60, 30 | 104 | 0.468 |
| | Scale-free features | Precuneus | 12, -57, 15 | 140 | 0.471 |
| IRASA offset | fMRI-MSE | Angular Gyrus | -48, -63, 42 | 142 | -0.465 |
| | | Precuneus | -12, -54, 18 | 134 | -0.485 |
| | SD BOLD | Precuneus | 9, -75, 48 | 131 | 0.460 |
| | MSSD BOLD | Precuneus | 9, -75, 48 | 99 | 0.440 |
| | ALFF | Precuneus | 9, -75, 48 | 126 | 0.456 |
| | Scale-free features | Precuneus and Superior Parietal Lobule | 21, -63, 33 | 254 | 0.458 |
| EEG-MSE | fMRI-MSE | Precuneus | 3, -60, 30 | 86 | 0.502 |
| | | Inferior Parietal Lobule | -48, -57, 39 | 147 | 0.489 |

**Table S6. Associations with all measures in ROI-level analyses.**

| FOOOF Workflow | fMRI Variability Metrics | Power 264 Network | r | $p_{uncorrected}$ | $p_{\_FDR}$ |
|---|---|---|---|---|---|
| FOOOF exponent | fMRI-MSE | Power177frontoparietalControl | -0.424 | < 0.001 | 0.026 |
| EEG-MSE | fMRI-MSE | Power177frontoparietalControl | 0.470 | < 0.001 | 0.003 |
| IRASA Workflow | fMRI Variability Metrics | Power 264 Network | r | $p_{uncorrected}$ | $p_{\_FDR}$ |
| IRASA exponent | fMRI-MSE | Power177frontoparietalControl | -0.478 | < 0.001 | 0.002 |
| | | Power187frontoparietalControl | -0.408 | < 0.001 | 0.020 |
| | | Power86defaultMode | -0.403 | < 0.001 | 0.020 |
| | | Power176frontoparietalControl | -0.372 | 0.001 | 0.042 |
| | | Power196frontoparietalControl | -0.368 | 0.001 | 0.042 |
| | | Power195frontoparietalControl | -0.365 | 0.001 | 0.042 |
| | | Power93defaultMode | -0.359 | 0.001 | 0.044 |
| | | Power194frontoparietalControl | -0.354 | 0.001 | 0.045 |
| | Mean BOLD | Power127defaultMode | 0.442 | < 0.001 | 0.012 |
| | | Power44somatomotorMouth | -0.408 | < 0.001 | 0.025 |
| | | Power184uncertain | 0.384 | < 0.001 | 0.042 |
| IRASA offset | fMRI-MSE | Power90defaultMode | -0.397 | < 0.001 | 0.038 |
| | | Power187frontoparietalControl | -0.384 | < 0.001 | 0.038 |
| | | Power216salience | -0.383 | 0.001 | 0.038 |
| | | Power86defaultMode | -0.379 | 0.001 | 0.038 |
| EEG-MSE | fMRI-MSE | Power177frontoparietalControl | 0.470 | < 0.001 | 0.003 |
| | SD BOLD | Power177frontoparietalControl | -0.413 | < 0.001 | 0.041 |
